# Development of functional OPA1-Halo plasmids for cell biology and structural studies

**DOI:** 10.64898/2026.12.21.775793

**Authors:** Katja Faelber, Lea Dietrich, Matthias Richter, Anje Sporbert, Moritz Winkler, Louisa Calabrese, Jeanette Schlegel, Ayleen Brand, Jana Kroll, Till Stephan, Stefan Jakobs, Alexander von der Malsburg, Oliver Daumke

**Author notes:** These authors contributed equally (Katja Faelber, Lea Dietrich).

## Abstract

Mitochondrial fusion and fission are important cellular responses to metabolic or environmental alterations. A key player of mitochondrial inner membrane (MIM) fusion is the dynamin-like optic atrophy protein 1 (OPA1). Despite recently published structural data on OPA1, its molecular mechanism of MIM fusion is still unclear. Here, we developed Halo-tagged OPA1 constructs for mammalian cell expression, which are suitable for high-resolution light microscopy studies and can be used for investigating OPA1 function in a cellular environment. In a structure-based approach, we found that insertion of the HaloTag after amino acid 209 yields a fusion-competent OPA1 construct, whereas the corresponding GTPase-deficient K301A variant was inactive. Deletion of the S1 protease cleavage site led to a constitutively long OPA1 isoform which showed efficient cellular mitochondrial fusion activity. In contrast, a constitutively short OPA1 version derived from isoform 5 failed to mediate mitochondrial fusion. Confocal and Stimulated Emission Depletion (STED) images of the OPA1 construct stained with the Halo-ligand JF646 showed small OPA1 assemblies at the periphery of mitochondrial tubes where MIM fusion occurs. Our OPA1 constructs provide a valuable toolset for exploring the mechanism of OPA1-mediated mitochondrial fusion in human cells.

**Multidisciplinary Abstract:** Mitochondria are highly dynamic organelles, which constantly fuse and divide in response to metabolic or environmental changes. They have a two-membrane architecture, where the mitochondrial outer membrane (MOM) envelops a larger, highly folded mitochondrial inner membrane (MIM). The dynamin-like GTPase OPA1 orchestrates the fusion of the MIM. Recent structural studies describe the assembly mechanism of OPA1 on tubulated liposomes, but the molecular mechanisms of OPA1-mediated MIM fusion in the native environment are still unclear. To explore this mechanism, a fluorescently labelled, fully active OPA1 construct which can be used for high-resolution light microscopy studies in mammalian cells is mandatory. Here, we employed a structure-based approach to insert a HaloTag with asymmetric linkers at different positions within the OPA1 sequence. An OPA1 fusion protein with a HaloTag inserted after amino acid 209 was able to maintain the mitochondrial network upon OPA1 depletion and was proteolytically processed into long and short isoforms similarly to wild-type OPA1. A constitutively long OPA1-Halo construct was fusion-competent, whereas constitutively short or GTPase-deficient variants failed to maintain network morphology. This study describes the development and validation of new OPA1-Halo plasmids ideally suited for analyzing OPA1’s mechanism in mitochondrial fusion.

**Method summary:** In a structure-based approach, we strategically introduced a HaloTag at different positions within the OPA1 sequence. Rescue experiments with these constructs in OPA1-depleted cells enabled us to select an OPA1-HaloTag construct that retains OPA1 function. The validated constructs provide a robust platform for future super-resolution light or correlative light and electron microscopy studies to explore OPA1’s localization and mechanism.

## Introduction

Mitochondria are the cellular powerhouses. They harbor the proteins of the oxidative phosphorylation machinery which uses electrons from NADH and FADH_2_ to synthesize ATP. ATP is the cell’s principal energy currency, fueling essential processes including the production of amino acids, fatty acids and other cellular building blocks (1, 2). Mitochondria have a double membrane architecture: The mitochondrial outer membrane (MOM) envelopes the mitochondrial inner membrane (MIM), which forms extensive tubular or lamellar invaginations called cristae (3).

Inside the cell, mitochondria assemble into tubular networks and extend as long branched tubes throughout the entire cytosol. Mitochondrial fusion and fission are highly regulated and depend, for example, on the metabolic status of the cell or on cell cycle progression (4–7). Several dynamin-related GTPases drive mitochondrial membrane remodeling processes. Dynamin-1-like protein (DNM1L/DRP1) mediates the scission at mitochondrial constriction sites (8, 9), whereas dynamin-like mitofusins mediate fusion of the MOM (10, 11). Optic Atrophy protein 1 (OPA1) is a key player of MIM fusion (12, 13) and is necessary for the maintenance of cristae morphology (14–16). The essential role of these dynamin-related proteins is underscored by the direct association of distinct disease-related mutations in their coding genes or the dysregulation of their expression with severe neurodegenerative diseases and cancer (17–20).

Since its discovery, many studies sought to uncover the mechanism of OPA1 in MIM fusion (15, 18, 19, 21), including work with the homologous mitochondria genome maintenance 1 (Mgm1) protein in yeast and other fungi (22–24). Guided by a mitochondrial targeting-sequence (MTS), OPA1 is imported into the mitochondrial intermembrane space (IMS) and processed into a long (L-) isoform, which is anchored to the MIM via its N-terminal transmembrane sequence (TMS). Proteolytic digestion of L-OPA1 at the S1 cleavage site by the zinc metalloprotease OMA1 or at the S2 cleavage site by the AAA protease YME1L produces its short (S-) isoform lacking the TMS. It was reported that a precise balance between the L- and S-OPA1 isoforms is required for normal mitochondrial morphology (25–27), while only L-OPA1 is strictly required for MIM fusion (28, 29). Furthermore, OPA1 function relies on its GTPase activity, which can be abolished by a K301A mutation located in the phosphate-binding loop of the GTPase domain (15, 30, 31).

Electron cryo-microscopy (cryoEM) structures of mouse and human OPA1 and crystal structures of the *Chaetomium thermophilum* and *Saccharomyces cerevisiae* Mgm1 protein (32–36) show a typical dynamin-like domain architecture with a GTPase domain (G domain), a bundle signaling element (BSE), a stalk domain and a membrane-binding paddle domain (see Figure 1A). In addition, several of these studies reported the oligomerization mode of OPA1/Mgm1 when bound to the surface of tubulated liposomes, which involved all four domains. Based on the structural and membrane reconstitution studies, several mechanisms for membrane fusion have been proposed (14, 35). Recently, an electron cryo-tomography study investigated the role of different OPA1 isoforms on crista architecture in mouse embryonic fibroblasts (MEFs) (37). How OPA1 mediates fusion of the MIM in its native mitochondrial environment, however, remains poorly understood. A major bottleneck is the limited knowledge of where and how OPA1 assembles during GTP-driven mitochondrial membrane fusion in mammalian cells. In particular, it is unclear which OPA1 isoforms participate in this process, where they assemble, and whether they act individually, sequentially or cooperatively to drive MIM fusion.

**Figure 1:**
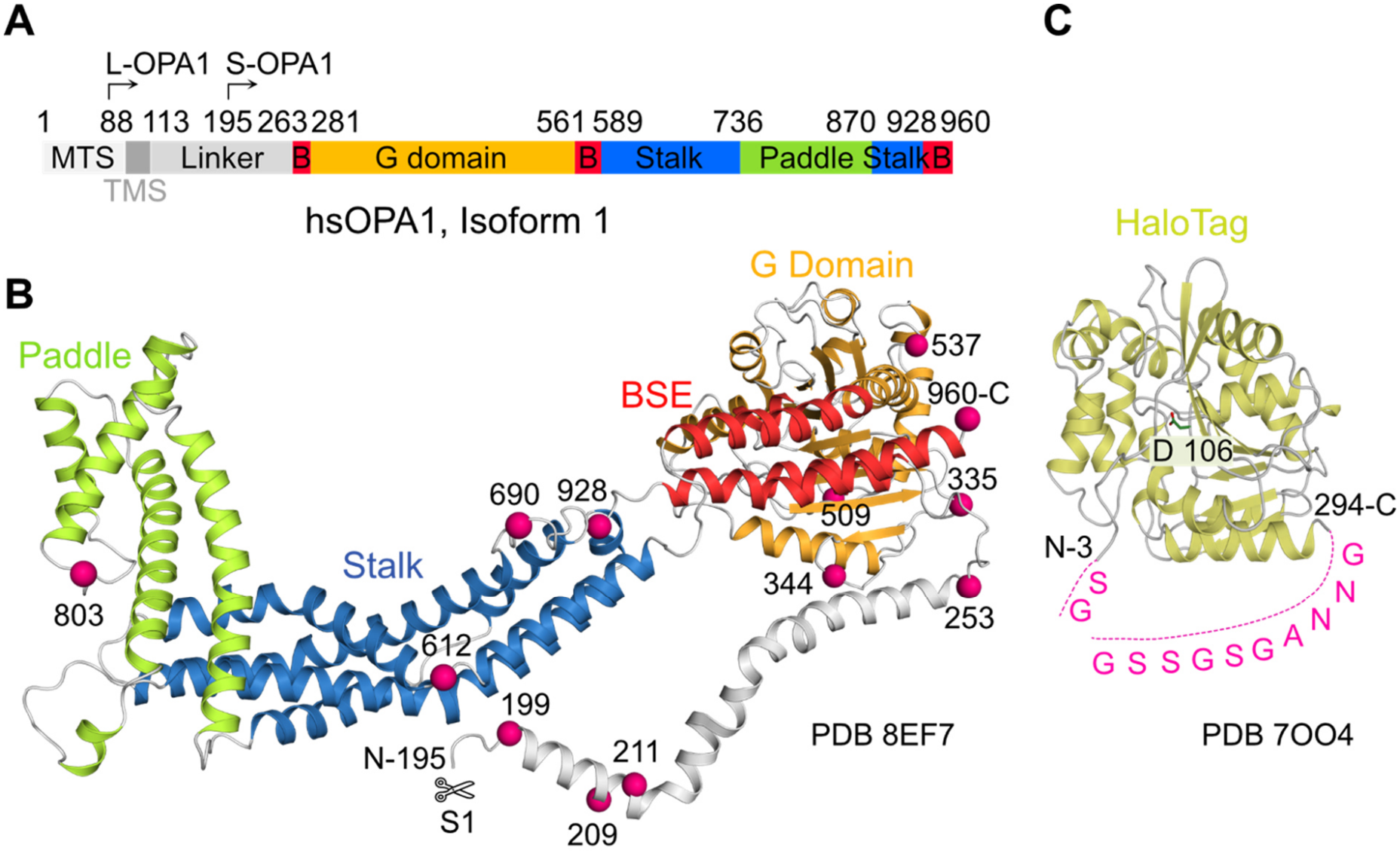
Structure-based HaloTag insertion strategy in OPA1. **A,** Domain and isoform architecture of OPA1. Numbers indicate the amino acids of the boundaries. MTS - mitochondrial targeting sequence; TMS - transmembrane segment; B - bundle signaling element (BSE); G domain - GTPase domain. Numbers refer to the human (hs) sequence of isoform 1. **B,** OPA1 structure (amino acids 195-960) with the positions of the HaloTag insertion indicated as pink spheres for the Cα atom and corresponding amino acid number, after which the HaloTag was placed. For the structure, OPA1 coordinates with the longest N-terminus before the core structure were used (PDB 8EF7). **C,** HaloTag structure (PDB 7OO4) with illustration of the linker in pink. HaloTag ligands spontaneously form covalent bonds to the central aspartate 106 (side chain displayed in green).

To address this question, isoform-specific fluorescent labeling of OPA1 in live and fixed cells is mandatory. Hence, we here describe new mammalian cell expression OPA1-HaloTag fusion constructs, which can be used for high resolution optical microscopy as well as in correlative light and electron cryo microscopy studies (CLEM). The HaloTag is a 33 kDa protein that forms a highly specific, irreversible covalent bond between aspartate 106 and Halo ligands (38). A wide range of membrane-permeable ligands are commercially available, enabling protein labeling with fluorophores across a broad spectrum of wavelengths for various microscopy approaches with specific labeling needs (39). Compared to most fluorescent protein domains, many HaloTag ligands offer superior photostability and significantly higher brightness (40).

To obtain a functional construct for mammalian cell expression, we analyzed the OPA1 structure to insert the Halo-tag into specific loop regions along its sequence. We subsequently explored the ability of these constructs to maintain the mitochondrial network after knockdown of the endogenous OPA1 (33). Previously employed OPA1 constructs used Myc of FLAG tags, which are small in size, but require fixation and immunolabeling for detection (15, 26, 41). OPA1 isoforms with a C-terminal GFP or RFP tag were expressed in wild-type cells to study colocalization with other proteins or to determine dominant-negative effects of mutants in heterooligomers with the endogenous protein (34, 42). However, as OPA1 is known to assemble into filamentous structures and undergo domain movements during membrane interaction and GTP binding and hydrolysis, steric hindrance by fusion domains at the C-terminus may impair its activity. An N-terminal fusion tag might interfere with processing of the Mitochondrial Targeting Sequence (MTS) and its import into the mitochondrial intermembrane space (IMS). Considering these caveats, our study establishes a versatile, functionally validated OPA1-HaloTag plasmid toolset that enables site-specific visualization and mechanistic dissection of OPA1 during MIM fusion in mammalian cells.

## Materials & Methods

### Constructs

To insert the HaloTag with asymmetric linker lengths into the OPA1 sequence, three PCR products with appropriate overhangs were generated using the primers shown in Supplementary Table 1. The first PCR fragment contains the OPA1 sequence up to the position of the HaloTag, the second fragment the HaloTag sequence, and the third fragment the sequence of OPA1 after the HaloTag up to the 3’ end. Cloning into the pCAGEN vector was performed for all constructs using standard Gibson assembly protocol (43) considering the sizes of the fragments and a 3:1 molar insert to vector ratio. For the K301A mutant in isoform 5 the 209X construct was used as template and two PCR fragments were generated and assembled into pCAGEN vector. For S-OPA1, first, the Halo Tag was inserted after amino acid 209 in isoform 5 as described above (Numbering is referenced to isoform 1). In a second step, this construct was used as template for inserting the siRNA resisted sequence. Sequences of the 209X hsOPA1-Halo toolset constructs are provided in the Appendix. Sequences of other constructs are available on request.

For siRNA knockdown, stealth siRNAs (sense 5-GGACCUUAGUGAAUAUAAATT-3, antisense 5-UUUAUAUUCACUAAGGUCCGG-3, Qiagen, SI03019429) targeting nucleotides 379-399 of endogenous OPA1 (5-CCGGACCTTAGTGAATATAAA-3) were used.

OPA1 isoform 1 was used for all L-OPA1 containing constructs and isoform 5 for constructing an S-OPA1 variant (27). A plasmid containing the OPA1 isoform 1 nucleotide sequence (www.uniprot.org accession O60313-1) including silent mutations in nucleotide range 379-399 for mediating resistance against siRNAs in the corresponding region was derived from ref. (33). The hsOPA1 isoform 5 (www.uniprot.org accession O60313-11) was synthesized at GeneScript and the sequence was adapted to contain the same siRNA resistance. Primers used for cloning the L-OPA1 and S-OPA1 variants of 209X OPA1-Halo are listed in Supplementary Table 1. The sequences of the OPA1-Halo constructs are listed in the Appendix.

The plasmid pcDNA3.1-mCherry-NLS to express mCherry in the nucleus of transfected cells was described in ref. (33).

### Cell culture

HeLa cells CL2 were kindly provided by Mike Ryan (Monash University). Cell identity was confirmed by the human cell line authentication service from Eurofins. Stock aliquots and cellular cultures after each experiment were tested negative for Mycoplasma infection using MycoStrip (InvivoGen). HeLa cells were grown in Dulbecco’s Modified Eagle’s Medium (DMEM, 4.5 g/l glucose, Gibco 41966-029) supplemented with 10% fetal bovine serum (FBS, Gibco 10270-106), 1% of Penicillin/Streptomycin stock solution (Penstrep, Gibco 15070-063, containing 5.000 U of penicillin und 5 mg/ml streptomycin), 50 µg ml^-1^ uridine from 50 mg ml^-1^ stock (Sigma U3003) at 37 °C and 5% CO_2_.

### HeLa cell assay for OPA1 activity

We used a previously described HeLa cell-based OPA1 activity assay (33), which is schematically displayed in Figure 2A. In short, HeLa cells were transfected with 150 ng pCAGEN-OPA1, 150 ng pcDNA3.1-mCherry-NLS and 1.7 µg empty carrier vectors (pCAGEN or pcDNA3.1) using Lipofectamine 3000 according to the manufacturer’s instructions (Invitrogen L3000001). After 24 h, the medium was exchanged and endogenous OPA1 expression was knocked down with 25 pmol siRNA (Qiagen Hs_OPA1_5 FlexiTube siRNA, SI03019429, RNAi-MAX kit, Invitrogen 13778-075). 24 h later, cells were split on coated high-precision coverslips (170 ± 5 µm) (0.05 % Trypsin/EDTA, Gibco 25300-054, poly-L-Lysine, Sigma P4707). Another 48 h later, the sample was incubated for 1h at 37°C temperature with 0.5 µM Halo ligand JF646 (Promega, GA1120) as specified by the manufacturer before fixation with 4% paraformaldehyde (PFA, Tebubio 0093663420). Mitochondria were immuno-labeled with rabbit anti-TOMM22 (Abcam 179826, 1:500 dilution) and a secondary donkey anti-rabbit antibody coupled to Alexa Fluor 488 (Invitrogen A21206, 1:500 dilution). Cells were then embedded with Fluoromount-G (Invitrogen 00-4958-02) or Prolong^TM^ Mountant (Invitrogen P36982). Each experiment contained four control samples: Empty pCAGEN vector without siRNA transfection; empty pCAGEN vector with siRNA transfection; pCAGEN siRNA resistant wild-type OPA1 expression without siRNA transfection; and pCAGEN siRNA resistant wild-type OPA1 with siRNA knockdown. Transfection with pcDNA3.1-mCherry-NLS was used for the identification of transfected cells.

**Figure 2:**
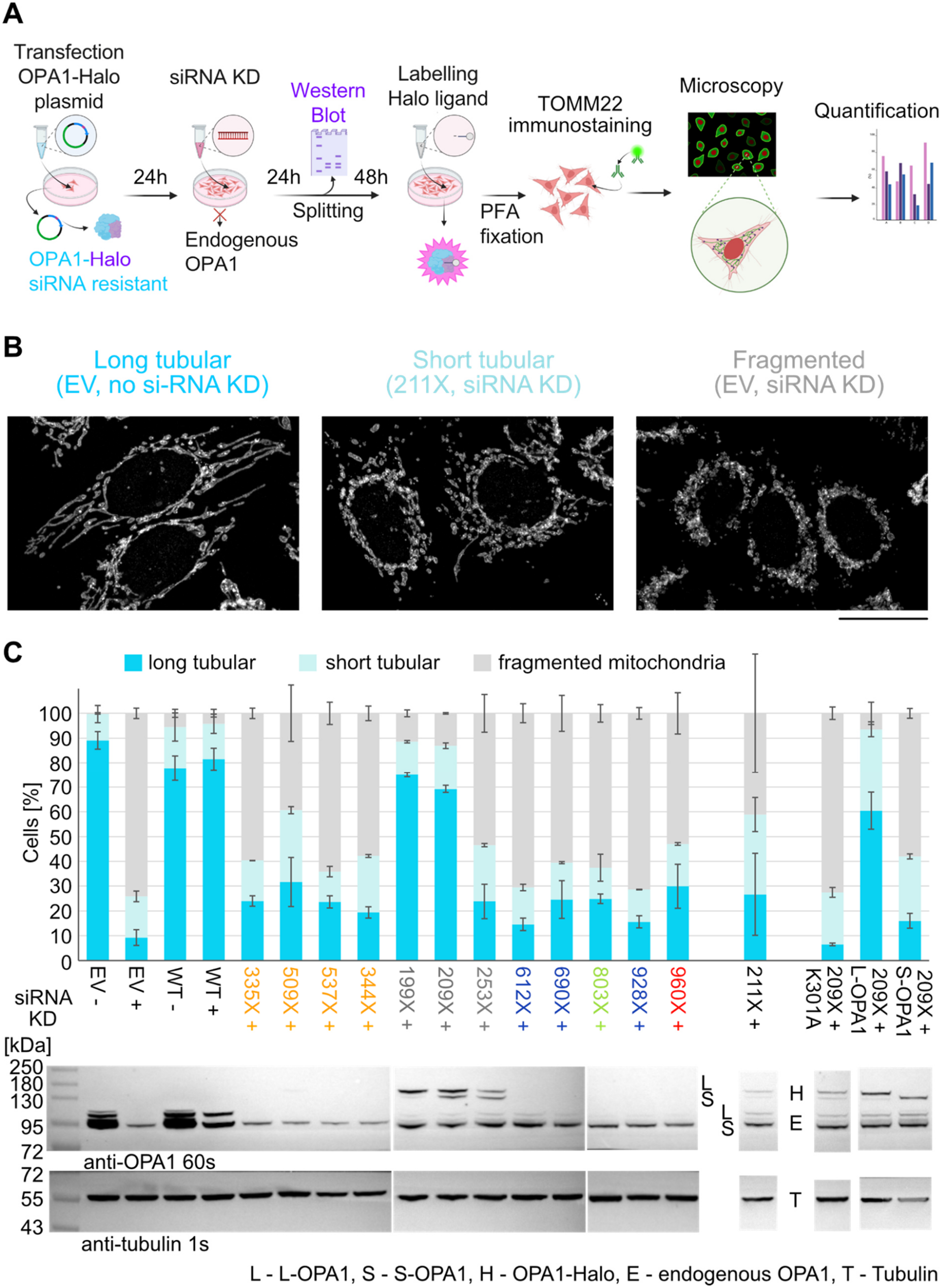
Identification of a fusion-active OPA1-Halo construct **A,** Illustration of the OPA1 activity assay, according to ref. (33). **B,** Examples of long tubular mitochondrial network (left), short tubular mitochondrial network (middle) or fragmented mitochondrial network (right) after siRNA KD of endogenous OPA1 and expression of siRNA resistant OPA1 constructs. The mCherry-NLS signal in the nucleus is not shown for clarity. Images show maximum intensity projections generated in Fiji. Scale bar 20 µm. **C,** Quantification of the mitochondrial network after expression of the initial twelve OPA1 plasmids with different HaloTag positions and siRNA KD of the endogenous OPA1. The mitochondrial network of transfected cells (with mCherry-NLS signal in the nucleus) was classified into long or short tubular or fragmented mitochondrial network as shown in B. The construct names refer to the amino acids after which the Halo-tag was inserted. Color code as in Figure 1, gray – HaloTag before core structure, orange – within G domain, blue – within stalk, green – within paddle domain, red – within BSE. Results of the controls (EV +/- siRNA KD, wild-type OPA1 +/- siRNA KD) are the averages of at least three independent experiments, with the error bars indicating the SEM. Results for the OPA1-Halo constructs are derived from two independent experiments, with the error bars indicating the range around mean, see also Supplementary Table 2 for numbers of validated cells. A shift by two amino acids (211X) did not improve the fusion activity. The corresponding K301A GTPase-deficient mutant was inactive. L-OPA1 isoforms in the 209X OPA1-Halo construct maintained the mitochondrial network, whereas S-OPA1 failed. Representative images of the OPA1 toolset are shown in Figure 3. Western Blot signal shows mixed L-/S-OPA1 isoforms for the 209X construct and predominantly L- or S-OPA1-Halo for the respective constructs. EV, empty vector, WT, OPA1 wild type without HaloTag.

For each sample, approximately 20 z-stacks with moderate expression levels of mCherry-NLS were collected on a Zeiss LSM 980 Airyscan microscope in the confocal mode or a Leica DMi8 microscope with 4-8 transfected transfected cells per z-stack. To allow for a comparison of expression levels, the laser power and gain were adapted before data acquisition to prevent detector saturation and kept constant during image collection of all samples. For evaluating mitochondrial morphology, file names were blinded using the script ‘Bash blind rename’ (see GitHub: https://github.com/ToledoEM/Bash-blind-rename) and after evaluation reversed by ‘Bash revert rename’ from the same software package. Blinded z-stacks were converted into maximum intensity projections in Fiji/ImageJ (44) in macro mode. After loading into the program and saving as one stack, maximum intensity projections were shuffled into random sequence. Macros were loaded for the following classification steps: Straight-line + keyboard command 1- for long tubular mitochondrial network, straight-line + keyboard command 2- for short tubular network or straight-line + keyboard command 3- for fragmented network and counting of every event in the Fiji ROI Manager. For every image, the mitochondrial network of mCherry-NLS expressing cells was classified into long tubular, short tubular or fragmented (see Figure 2B for representative images) by using the straight-line tool and adding the respective number of the network classification. Dividing or apoptotic cells were excluded from analysis. Only cells with moderate expression levels of mCherry-NLS were considered and are shown in Supplementary Figure 1. For consistency, image evaluation from one experiment was done by the same person (blinded to all conditions) on the same day under identical conditions (monitor, shaded window). For evaluation of the mitochondrial network, the TOMM22 signal was used for the classification of the mitochondrial network. The signal from the HaloTag was not used for the analyses. Formatting of the final table was supported by *ChatGPT*-6.2, OpenAI, controlled and further evaluated in an Excel sheet (Microsoft Corporation 2024) and illustrated with the Affinity suite (Serif Europe, 2026).

### Western Blots

To assess expression levels of OPA1-Halo isoforms, we performed an immunoblot analysis for every experiment as described in (33). In short, harvested cells were lysed in 20 mM HEPES, pH 7.2, 150 mM NaCl, 0.5% Triton X-100 and EDTA-free complete protease inhibitor cocktail (Roche), incubated at 4 °C for 30 min and then centrifuged for 10 min at 15,000 × g. The supernatant was harvested and the protein concentration determined via Bradford or BCA assay (Rotiquant, Roth K015.1, Pierce 23227) using a Tecan Infinite M200 plate reader. The final concentration was adjusted to 2.0 µg µl^-1^ and mixed with Laemmli buffer. After 10 min incubation at 65 °C, 22 µg of each sample was loaded onto an SDS-PAGE (NuPAGE™ 4 - 12% Bis-Tris polyamide gel, 1.0 mm, 10 well, Invitrogen NP0321), with one lane of Prestained Marker (New England Biolabs P7719). After the separation in MOPS buffer (MOPS SDS running buffer 1X, NuPAGE, Invitrogen NP0001), the proteins were blotted using the Power Blotting Station with Blotting transfer stacks mini (10 min, 25 V, 1.3 A, Invitrogen, PB5210). The membrane was blocked in TBST-Mi (20 mM Tris pH 7.5, 150 mM NaCl and 0.1% Tween-20, 5% (w/v) milk powder). After cutting the membrane at 70 kDa, the upper piece was stained with anti-OPA1 (BD Biosciences, 612607, 1:500) and the lower piece with anti-α-tubulin (Abcam, ab7291, 1:500 or 1:1000) for 1 h at room temperature. After washing with TBST, the membranes were incubated with the secondary antibody (1:500 goat anti-mouse, horseradish peroxidase conjugate, Invitrogen G21040). After washing with TBST, the membrane was incubated with chemiluminescent substrate according to manufacturer (Supersignal West Pico solutions, Thermo Scientific 1863098) shortly before signal detection with a LAS4000 (Fujifilm) or an iBright 1500 (Invitrogen) system. Same exposure times were used for comparative conclusions (1s for anti-tubulin, 60 s for anti-OPA1).

### Airyscan Microscopy

Images were acquired using a Zeiss LSM 980 confocal microscope equipped with an Airyscan 2.0 detector, mounted on an inverted Axio Observer.Z1 stand. Image acquisition and processing were performed with ZEN blue edition, version 3.9. Imaging was performed with a C-Plan-Apochromat 63×/1.40 Oil DIC M27 objective (working distance 0.14 mm) and immersion oil with a refractive index of 1.518 (special formulation for Airyscan) at room temperature.

Fluorophores were excited with diode laser lines at 488 nm (Alexa Fluor 488), 561 nm (mCherry) and 639 nm (JF646), with laser power set to 0.6, 0.3 and 0.7 %. Emission was collected using the Airyscan detector carefully aligned prior to imaging. Channels were acquired sequentially to minimize spectral crosstalk.

Images were acquired in Super Resolution (SR) mode to reach optimal sampling resolution. The frame size was 1887 × 1887 pixels at 1.7 × zoom, with a pixel dwell time of 1.24 µs, mono-directional scanning, no averaging, and a pixel size of 0.043 µm × 0.043 µm. z-stacks were acquired with a step size of 0.13 µm to cover the entire cell. Raw Airyscan data were processed in ZEN using the Airyscan Processing function with a manual strength of 9.0 (JF646), 4.0 (mCherry), 9.0 (Alexa Fluor 488), identical for all channels and samples in 3D mode, see Supplementary Figure 2.

Deconvolution was performed with raw data using the Good’s Maximum Likelihood Estimation Algorithm (standard strength, 20 iterations, Professional, version 26.10, Scientific Volume Imaging, Hilversum, The Netherlands). Deconvolved images were subsequently visualized and analyzed in Imaris (Oxford Instruments, v11.0). To ensure comparability across samples, all images were acquired and processed under identical instrument and processing settings. Brightness and contrast were adjusted linearly for all images.

### STED nanoscopy

Stimulated Emission Depletion (STED) imaging was performed on an Abberior STED Expert Line system built on an inverted Olympus IX83 stand with a quad-beam scanner and controlled by iMSPECTOR 2025.10.22589. The system was equipped with an Olympus UPLSAPO 100×/1.4 NA oil-immersion objective. Fluorophores were excited with 485 and 640 nm diode lasers and emission signal of JF646 was depleted with 775 nm STED laser. Depletion beams were shaped by spatial light modulators into a 2D (xy) donut. Fluorescence was detected by single-photon-counting avalanche photodiodes through fixed emission filters of green 510/30 nm and far-red 685/70 nm and a pinhole of 1 AU (50 µm).

Further acquisition parameters were: pixel size 14 x 14 x 120 nm (xyz), pixel dwell time 5 µs, line accumulations 3, excitation power 25% (488 nm), 8.2% (640 nm), STED power 20% in a line sequential scan.

STED images with Nyquist-Shannon sampling resolution were deconvolved using Huygens (Professional, version 26.10, Scientific Volume Imaging, Hilversum, The Netherlands). Theoretical point spread functions were calculated from the acquisition parameters (numerical aperture 1.40; emission/excitation wavelengths per channel; lens immersion refractive index 1.518). Deconvolution was performed using the Classic Maximum Likelihood Estimation Algorithm (standard strength, 30 iterations). Raw Data are shown in Supplementary Figure 2.

### Artificial intelligence-based tools

ChatGPT-6.2 (OpenAI, 2026) was used for language editing and proofreading during the final preparation of this manuscript. All generated suggestions were critically reviewed.

## Results & Discussion

To identify possible positions for inserting a HaloTag into the OPA1 sequence without perturbing the structure or function of the protein, we analyzed an OPA1 model structure derived from Alphafold2 (45) and the published structures of OPA1 and Mgm1 oligomers (33–35). We selected positions in twelve loop regions spread across the G domain, BSE, stalk and paddle domain (see Figure 1). To accommodate for the 35 Å distance between the N- and the C-terminus of the Halo-tag (PDB 7OO4) (46), we included asymmetric linkers between OPA1 and the Halo-tag: GS (single-letter amino acid code) at the N-terminus of the HaloTag and GNNAGSGSSG at the C-terminus. These linkers were predicted to be sufficiently long to connect the C-terminus of the Halo-tag back to its N-terminus and therefore allow its insertion into the OPA1 protein without disturbing its structure. The respective siRNA resistant constructs were cloned into the pCAGEN vector (47).

The activity of the constructs was validated using a recently described OPA1 fusion assay (33). The OPA1-Halo plasmids were expressed together with an mCherry-NLS plasmid to identify transfected cells and to estimate expression levels, followed by the siRNA knockdown of endogenous OPA1. After incubating with the Halo ligand JF646 and immunostaining of mitochondria with an antibody against TOMM22, ∼ 20 confocal microscopy images with approximately 4-8 transfected cells per sample were collected.

The mitochondrial network of transfected HeLa cells with a moderate mCherry signal in the nucleus was classified into long tubular, short tubular or fragmented as previously described (26, 33, 48) (see Fig 2B for representative images, Supplementary Figure 1 for expression levels): A long tubular mitochondrial network was characterized by extended and interconnected mitochondria spanning the entire cytosol, a short tubular mitochondrial network showed shorter mitochondrial fragments, which frequently did not spread throughout the whole cell. For fragmented mitochondria, only short, spherical mitochondria were observed, most often distributed close to the nucleus. For the evaluation of the OPA1 fusion activity, only the mitochondrial network morphology, as indicated by the TOMM22 stain was considered.

The control experiments using an empty vector (EV) showed an intact mitochondrial network with 89% of cells displaying a long tubular and 11% a short tubular network. siRNA knockdown (KD) of OPA1 led to 74% of cells having a fragmented network, with only 9% displaying a long tubular network, clearly confirming the crucial role of OPA1 in mitochondrial fusion. Re-expression of native OPA1 (without a HaloTag) restored the mitochondrial network to nearly control levels.

An initial screen with twelve OPA1-Halo constructs containing HaloTag insertions at various positions showed that most of the constructs did not rescue the mitochondrial phenotype after OPA1 siRNA KD. This primarily concerned the expression of OPA1 constructs with HaloTag insertions in the G domain (after amino acid 335, 344 or 537), in the stalk (after amino acid 612, 690 or 928) or in the paddle domain (amino acid 803) which resulted in predominantly fragmented mitochondria (see Figure 1A, Figure 2C). In Western blots, the corresponding proteins were not detectable indicating that the insertion of the HaloTag at these positions impaired protein expression, folding or stability. Both long- and short isoforms were detected when the HaloTag was inserted N-terminal to the first BSE segment after amino acid 253; however, the mitochondrial network was not restored. Similarly, only minor fusion activity was observed when the HaloTag was inserted at OPA1 position 509 in the G domain or at the C-terminus of the protein at position 960. The latter position was used in previous studies to explore OPA1 MIM fusion activity (34, 42).

In stark contrast, mitochondrial morphology was efficiently retained when the HaloTag was placed in the region between the S1 cleavage site and the beginning of the OPA1 core structure after amino acids 199 or 209 (construct 199X and 209X, respectively). The insertion at residue 199 led to mostly the long-OPA1 isoform, whereas insertion at residue 209 produced a long and short isoform in a similar ratio as the endogenous OPA1 protein (Fig 2C). The proximity of the HaloTag to the proteolytic S1 cleavage site, which is located between amino acids 194 and 195, might sterically hinder the cleavage to S-OPA1-Halo in the 199X construct. Based on the L- / S-OPA1 processing pattern and the mitochondrial network morphology, we selected the 209X OPA1-Halo construct as best hit.

Next, we sought to explore whether a shift of the HaloTag position around position 209 may further increase its fusion activity. However, no improvement compared to 209X could be detected when the HaloTag was inserted after amino acid 211 (211X construct) (Fig. 2C). In our assays, this variant showed lower expression levels compared to the 209X construct, and mitochondrial morphology displayed a higher variance. However, expression levels of the OPA1-Halo constructs may differ in other cell lines or using alternative transfection protocols.

Consistent with previous findings in HeLa or MEF cells (15, 30, 31), we found that the GTPase-deficient 209X construct containing the K301A mutation failed to rescue the mitochondrial network, despite efficient protein expression. This demonstrated that GTP hydrolysis is essential for MIM fusion.

The deletion of the S1 cleavage site (amino acids 190-200) leads to a constitutively long isoform (L-OPA1, numbering is referenced to native OPA1 isoform 1) (27, 49). When inserted into the 209X construct, L-OPA1-Halo alone shows a substantial rescue, similar to the original 209X construct (Figure 2, 3, 4). In contrast, previous studies showed that isoform 5 is processed entirely into the short isoform S-OPA1 (50). When isoform 5 209X OPA1-Halo was expressed, it did not restore mitochondrial morphology, although S-OPA1 was efficiently produced (Figure 2, 3, 4). These observations are in agreement with earlier findings that L-OPA1, but not S-OPA1, is sufficient for mitochondrial network maintenance (28–30, 51).

**Figure 3:**
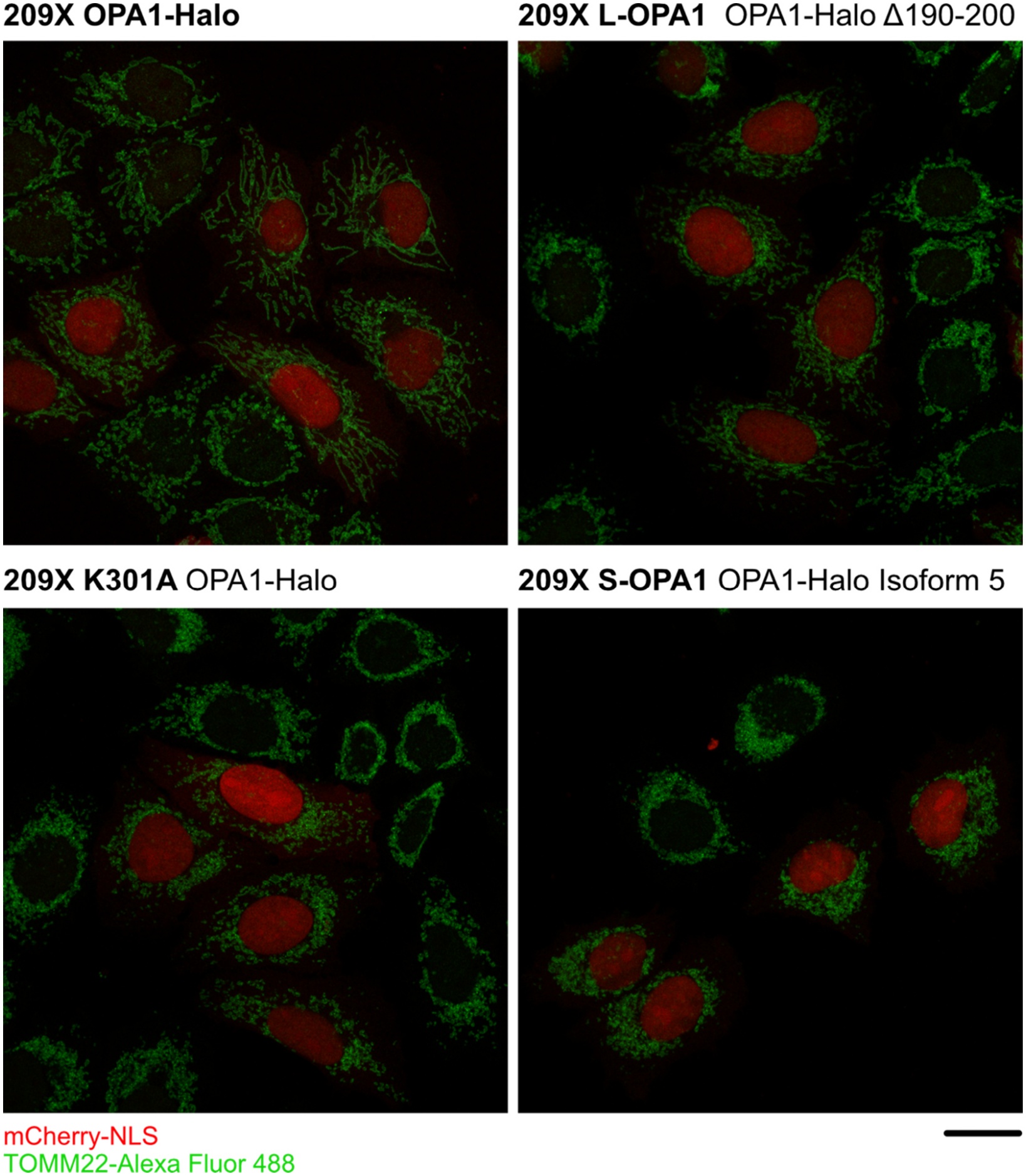
Representative images of the 209X OPA1-Halo constructs Representative maximum intensity projections used for evaluation of the mitochondrial network (labeled with TOMM22-Alexa Flour 488 in green) for the OPA1-Halo constructs 209X, 209X K301A, 209X L-OPA1-Halo, 209X S-OPA1-Halo (Toolset). mCherry-NLS in the nucleus (red) is an indicator of an OPA1-Halo transfected cell. The mitochondrial network of those cells was classified into long tubular, short tubular or fragmented. Non-transfected cells with no mCherry-NLS signal show a fragmented mitochondrial network and serve as internal control. Scale bar 20 µm.

In a proof of principle, Airyscan (Figure 4A) or STED data (Figure 4B) on HeLa cells expressing the 209X OPA1-Halo construct confirmed the distribution of OPA1 at the mitochondrial membrane, revealing the suitability for high- and super-resolution light microscopy. Remarkably, OPA1, the constitutive L-OPA1 and S-OPA1 versions showed punctate signals at the tips of or within the mitochondrial network which may indicate fusion-competent sites. These results clearly indicate the potential of our new fluorescently labeled, functional OPA1 constructs as a powerful platform for further studies dissecting the complex molecular mechanisms of OPA1 function in its mammalian cellular environment.

**Figure 4:**
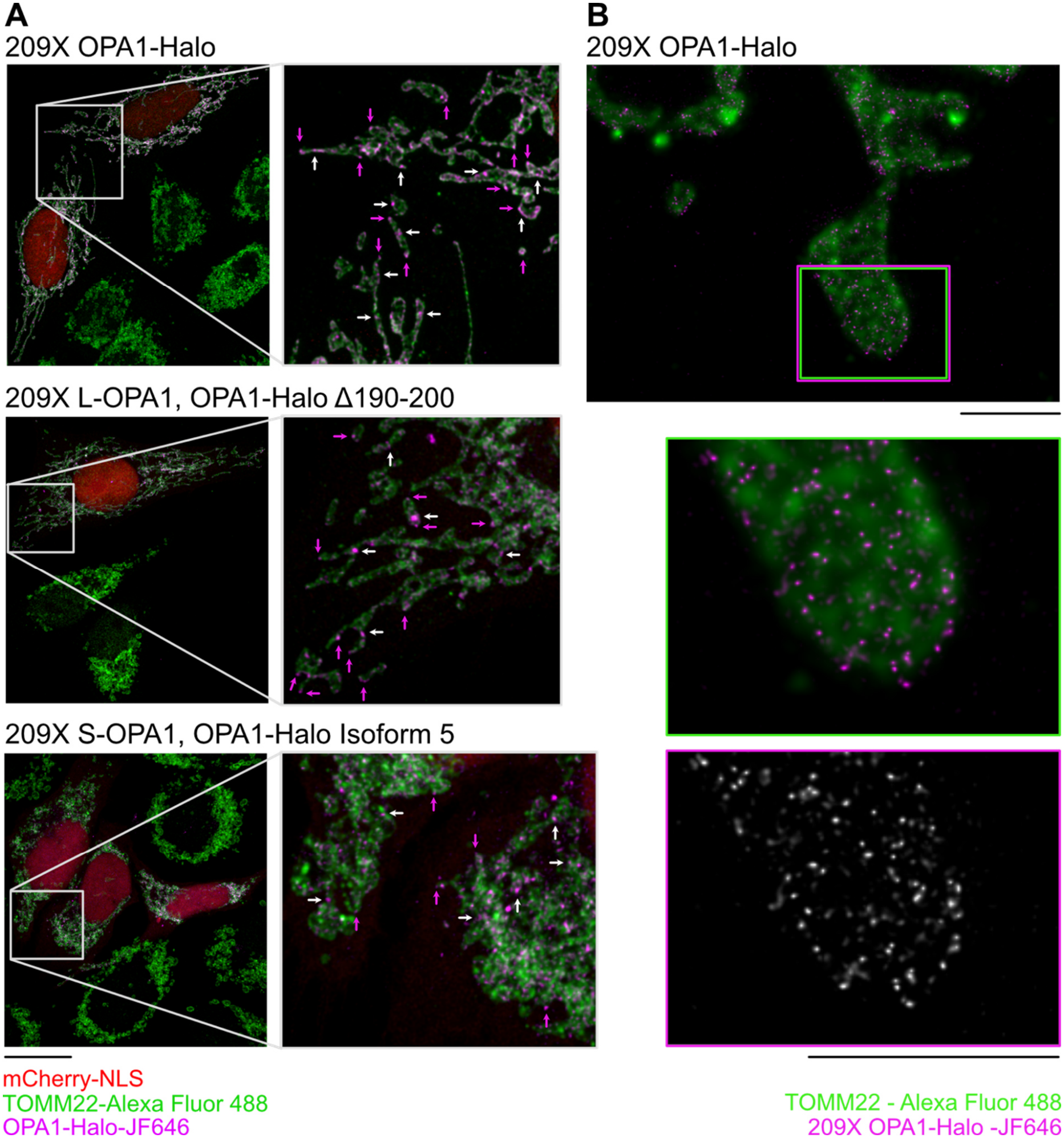
Localization of OPA1-Halo by high and superresolution light microscopy **A,** Deconvolved Airyscan images and magnification (maximum intensity projection, MIP) of the indicated 209X OPA1-Halo constructs expressed in HeLa cells. mCherry-NLS indicates the nucleus (red) and TOMM22-Alexa Fluor 488 the mitochondrial network (green). The JF646 signal (magenta) clearly shows the distribution of 209X OPA1-Halo on the tips of mitochondria (magenta arrows) or within the mitochondrial network (white arrows). Scale bar 20 µm for overview images (left). **B,** Deconvolved STED images (MIP) of 209X OPA1-Halo expressed in HeLa cells and stained with JF646 (magenta) overlaid with confocal image of TOMM22-Alexa Fluor 488 (green) indicating the mitochondrial network (top and zoom in green box). The JF646 signal (green box: magnification, magenta box: single channel panel, JF646 in gray scale) clearly shows the distribution of 209X OPA1-Halo in the mitochondria, which will allow further analysis of OPA1 localization during MIM fusion. Scale bars 2 µm. Raw data are presented in Supplementary Figure 2.

### Conclusion and future perspective

In this manuscript, we show that a HaloTag with the described asymmetric linkers can be placed after amino acid 209 without interfering with the expression or fusion activity of OPA1 in HeLa cells. The 209X OPA1-Halo construct is proteolytically processed similarly to the wild-type OPA1 protein, allowing a direct comparison of the two constructs. In addition, using the introduced constitutive L- or S-OPA1-Halo constructs, the individual contribution of each isoform and the activity of defined ratios of L-/S-OPA1 can be investigated. The K301A mutation highlights how these constructs can be used to study the roles of specific OPA1 domains or distinguish between catalytic and non-catalytic roles of OPA1 in maintaining mitochondrial membrane architecture.

The described OPA1-HaloTag fusion constructs enable flexible fluorescence OPA1 labeling for confocal or STED microscopy in fixed or living cells. The emission wavelength can easily be adjusted by selecting different Halo ligands. Alternatively, fluorescent tags such as mStayGold (52), EGFP (53) or mCherry (54) may be inserted after amino acid 209 with a similar linker to produce a functional OPA1 protein omitting the labeling step. In our study, the described OPA1-Halo plasmids were used in combination with OPA1 siRNA KD, but comparable results are expected with OPA1-knockout cells (27).

Despite decades of research, the molecular mechanism of OPA1 in MIM fusion and the molecular consequences of individual mutations remain poorly understood. Here, we describe an OPA1-HaloTag plasmid toolset for expression in mammalian cells that can be readily employed to explore OPA1 functions in human cells using super resolution microscopy or CLEM. By allowing selective expression of individual OPA1 isoforms or the precise introduction of disease-related mutations, this construct portfolio allows to dissect isoform-specific molecular mechanism, map interaction partners or define how specific variants contribute to mitochondrial dysfunction and disease.

## Article highlights

Generation of a toolset of fluorescently labelable OPA1-Halo plasmids for mammalian cell expression (native OPA1, K301A GTPase inactive mutant, L- and S-OPA1variants).

Allows STED and CLEM studies on OPA1.

## Author contributions

KF and OD designed initial OPA1-Halo constructs and experiments. LD, TS, SJ and AvdM advised on construct design. KF, LC, JK and AvdM optimized the HeLa cell activity assay for the OPA1-Halo constructs. KF, LC, JS, AB performed Western blots. KF, LD, MR, AS, MW, LC, AvdM performed microscopy experiments. KF, MR, AS, MW collected Airyscan and STED data, MR and MW deconvolved images. MR, AS, MW, JK contributed to image analysis. KF and OD wrote the manuscript, with input from all authors.

## Acknowledgements

We thank Martin van der Laan and Karina van der Malsburg for helpful discussions.

## Financial disclosure

This work was supported by the German Research Foundation (DFG) – Research Unit 2848 (FOR 2848, project number 401510699) “Nanoscale Architecture and Heterogeneity of the Mitochondrial Inner Membrane”.

## Competing interest disclosure

The authors declare no competing interests.

## Ethical disclosure

Not applicable. This study exclusively utilized commercially available, established human HeLa cell lines and standard plasmid vectors.

## Notes

### Competing Interest Statement

The authors have declared no competing interest.

